# Discovery of gnavocin, a narrow-spectrum antibiotic protein, produced by Crohn’s disease-associated *Mediterraneibacter gnavus*

**DOI:** 10.64898/2026.12.22.776004

**Authors:** Ngoc T. T. Pham, Yuki Sugimoto, Allison S. Walker, Sarah E Bonitatibus, Amelia Koziara, Jon Clardy, Matthew T. Henke

## Abstract

Disturbance to gut microbiome structure can alter host immune responses, such as exacerbating inflammation in inflammatory bowel disease (IBD). Direct antagonism between bacteria via antimicrobial molecules at least partly shapes community structure. In Crohn’s disease, a subtype of IBD, *Mediterraneibacter gnavus* not only increases in abundance, but Crohn’s-associated isolates also form a distinct clade. As part of a larger effort to understand how these two *M. gnavus* clades contribute to Crohn’s, we investigated whether isolates from healthy donors and Crohn’s patients produce antimicrobial molecules that mediate interbacterial antagonism. We identified and purified an antibacterial protein that we have named gnavocin. This 109-amino acid bacteriocin is made by IBD-associated *M. gnavus*, and exhibits narrow-spectrum activity, inhibiting only closely related *M. gnavus* strains. Mutants with gene disruption confirms that gnavocin provides a competitive advantage to producing strains in co-culture. The biosynthetic gene cluster (BGC) of gnavocin contains genes putatively associated with cell-wall biosynthesis and quorum-sensing, and this BGC is unique to *M. gnavus* and is significantly enriched in metagenomics data from multiple Crohn’s cohorts. These findings provide insight into intraspecific antagonism within *M. gnavus* strains.

## IMPORTANCE

*Mediterraneibacter gnavus* is elevated in the guts of people with Crohn’s disease regardless of demographics, yet the reasons for this association have not been determined. Because *M. gnavus* abnormal abundance and loss of microbiome structure correlate with disease activity, identifying antimicrobial molecules involved in bacterial antagonism can deepen our understanding the roles of *M. gnavus* in Crohn’s disease and enable targeted therapies. Our study reveals gnavocin, a narrow-spectrum bacteriocin, produced by many isolates implicated in Crohn’s disease.

## INTRODUCTION

Inflammatory bowel disease (IBD) is a group of incurable chronic inflammatory disorders of the gastrointestinal tract that imposes a growing physical and financial burden worldwide.^1^ Crohn’s disease, a form of IBD characterized by patchy lesions and transmural intestinal damage,^2^ likely arises from interplay between genetic predisposition and the gut microbiota.^3^ In fact, genome-wide association studies for Crohn’s disease have identified variants in NOD2 and ATG16L1 genes which are thought to dysregulate immune responses to microbial factors via intracellular receptors and autophagy, respectively.^4,5^ In parallel, the gut microbiota of individuals with Crohn’s disease also exhibits compositional alterations and reduced microbial diversity compared to those of healthy individuals, a state known as gut dysbiosis. The pro-inflammatory role of gut dysbiosis in Crohn’s disease has also been widely recognized from experimental rodent models and clinical studies.^6,7^ Profoundly, germ-free mice colonized with fecal microbiota from Crohn’s disease patient developed patchy inflammation and recruited similar inflammatory response to Crohn’s disease.^8^ Many have attempted to pinpoint causal microbes that drive gut dysbiosis and inflammation in Crohn’s disease and to identify how they mediate these processes,^9,10^ yet no clear answers have emerged. By identifying microbial factors that could underlie microbiome dysbiosis in disease, new strategies for disease diagnosis and treatment may be revealed.

Gut microbes, largely bacteria, produce specialized antimicrobial molecules that enable them to establish and maintain their niches.^11–13^ Multiple studies have demonstrated increased relative abundance of *Mediterraneibacter gnavus* (formerly *Ruminococcus gnavus*), an anaerobic Gram-positive bacterium, in patients with Crohn’s disease.^9,10,14^ In fact, *M. gnavus* is a core member of the microbiome that present in more than 90% of healthy adults from Europe and North America. This bacterium early colonizes from infancy and stays through adulthood, albeit at low abundance (roughly 0.1 to 0.3 %).^15–17^ By sequencing and analyzing isolate and metagenome-assembled genomes (MAGs) of *M. gnavus*, multiple studies have observed a stark separation into at least two clades: one was enriched in isolates from healthy people, and one was enriched in isolates from IBD patients.^15,16,18^ Previously, we found that many health-associated strains of *M. gnavus* synthesized a capsular polysaccharide, while the IBD-enriched clade lacked this capsule. Capsular polysaccharides promote tolerogenic immune responses, whereas *M. gnavus* strains without the capsule triggered pro-inflammatory TNFα signaling *in vitro*.^19^ Intriguingly, the Longitudinal Stool Study (LSS) tracked the gut microbiomes of patients over time and observed strain replacement between *M. gnavus* clades, which positively correlated to disease severity.^15^ Therefore, we wonder if *M. gnavus*-derived antibacterial molecules may mediate strain replacement, favoring *M. gnavus* isolates implicated in Crohn’s disease.

In this study, through intraspecific competition screening, we discovered, purified, and characterized a novel antibiotic protein (bacteriocin) made by *M. gnavus* isolates RJX1122, RJX1126, and RJX1127 from people with Crohn’s disease. We have named this antibiotic protein gnavocin. Gnavocin has a narrow spectrum of activity, only inhibiting the growth of other *M. gnavus* strains. This bacteriocin is synthesized as a 134 amino acids precursor, which includes a 25-residue signal peptide, to yield mature, secreted 109-residue gnavocin lacking any post-translational modifications. We identified the hypothetical biosynthetic gene cluster (BGC) of gnavocin and showed that the BGC is exclusive to *M. gnavus*, but it is sporadically distributed across *M. gnavus* strains. While the entire BGC, including its putative regulation system, transport, and immunity domains, is highly conserved, the expression of gnavocin varies from strain to strain. We successfully disrupted the gnavocin gene in *M. gnavus* strain MSK.22.24 using the Clostron methodology.^20^ Loss of inhibitory effect in gnavocin-disrupted mutants toward the indicator strain RJX1120 confirmed the necessity of the bacteriocin for the inhibitory effect. Using MetaQuery^21^ as well as analyzing IBD-relating public fecal metagenomics databases, we found that the gnavocin gene was significantly higher in patients with Crohn’s disease compared to healthy controls from different studies. Further, untargeted meta-proteomics shows that gnavocin was expressed and detected in healthy control and pediatric patients with IBD.

## RESULTS

### Mediterraneibacter gnavus IBD-associated strains produced a bacteriocin that inhibits other *M. gnavus* strains

In 2017, Hall and co-workers showed a distinct clade of IBD-enriched *M. gnavus* strains absent in the healthy control. Intriguingly, a transient shift in the relative abundance of IBD-enriched *M. gnavus* suggested a potential competition among *M. gnavus* strains. To test this possibility, we performed two assays (i.e., cell-free supernatant spotting and colony overlay) in parallel with twelve isolates of *M. gnavus.* We observed the inhibition and recorded the interaction among twelve strains in a table (Supplemental fig.1). When strains were spotted on plates and given 24 hours to grow before being overlaid with a soft agar containing another *M. gnavus*, we observed that three *M. gnavus* strains in the IBD-enriched clade (RJX1122, RJX1126, and RJX1127) inhibited the same strains, including the type strain ATCC29149 (Fig. 1A). The cell-free supernatant (CFS) from these strains also exhibited the same inhibitory effect on the growth of the strains. These observations collectively indicated that the three strains might produce the same, soluble antibacterial molecule(s), which were constitutively expressed without contact dependence between bacteria (Fig. 1A). Because CFS from these 3 strains could inhibit nearly all other strains in our screen, we decided to further characterize this antibacterial molecule. The strain RJX1127 was used to grow on a larger scale for the purification of molecules, as it showed the strongest inhibitory activity, potentially indicating the highest production levels. We also chose the most susceptible strain, RJX1120, as the indicator strain for activity-guided purification and bioactivity assays. Instead of using agar plates, we tested the bioactivity in liquid form, which helped maintain consistent, quantitative results and preserve the limited material.

**Figure 1:**
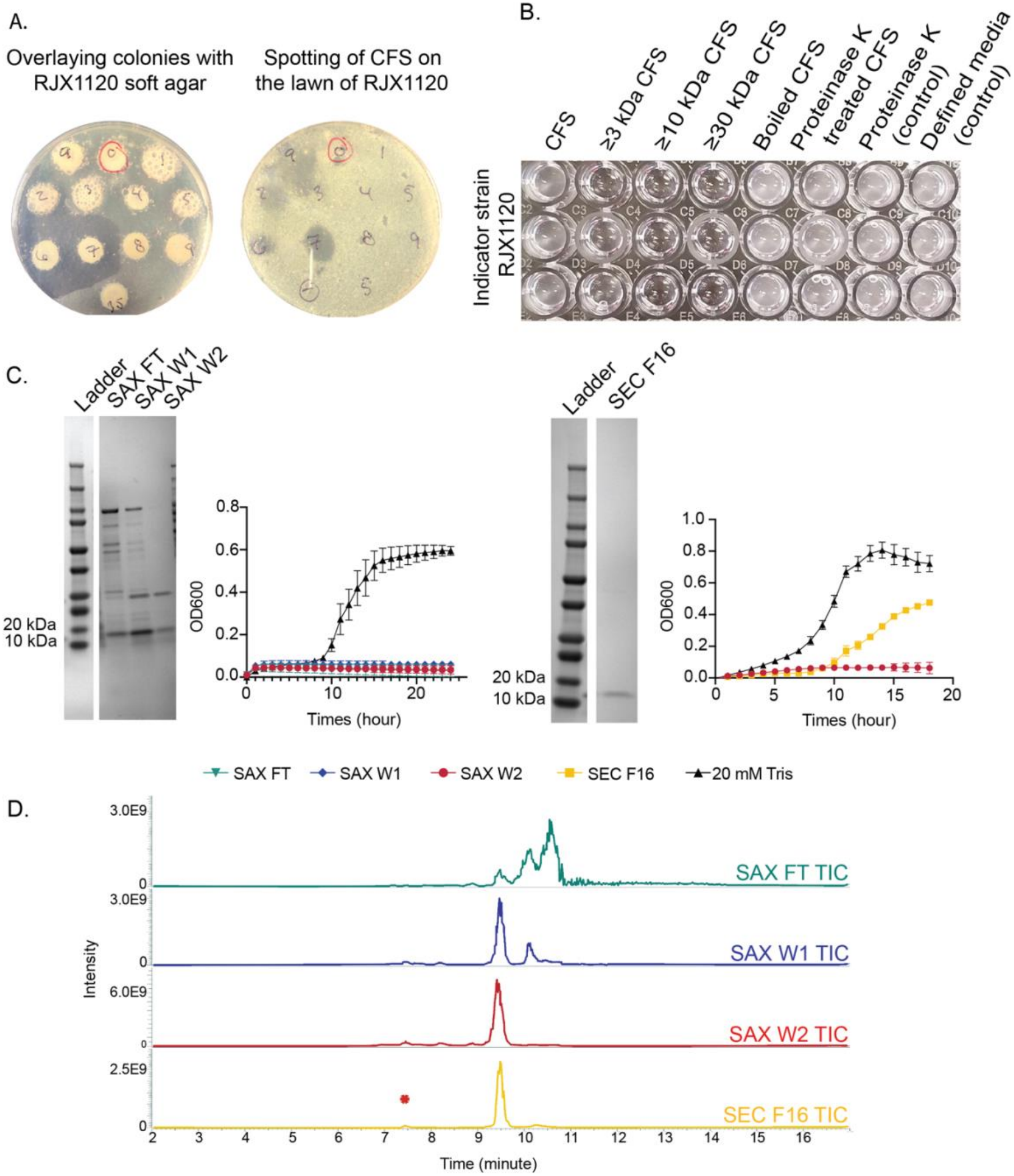
Discovery and bioactivity-guided purification of gnavocin produced by IBD-associated *M. gnavus* RJX1127. (A) Two representative plates for initial competition screening among twelve strains (9-top: RJX1119, 0: RJX1120, 1: RJX1121, 2: RJX1122, 3: RJX1123, 4: RJX1124, 5: RJX1125, 6: RJX1126, 7: RJX1127, 8: RJX1128, 9-bottom: ATCC29149, 35 or 5-bottom: ATCC35913). The red circle indicates the indicator strain RJX1120. The plate on the left represented the overlaying of soft agar RJX1120 over 12 opaque white colonies. The plate on the right represented the spotting of CFS on the lawn of RJX1120. The clear zones indicated the inhibition zones. CFS: Cell-free supernatant. (B) Growth inhibition of the indicator strain RJX1120 after 16 hours of treatment with 10% of CFS and modified CFS, either being concentrated with different molecular weight cut-off spin-filters, being boilded, or being treated with proteinase K (20 μg/mL). (C) SDS-PAGE gels showed the proteins profile in active fractions and their corresponding growth curve of the indicator strain RJX1120 overnight. The molecular weight of the bacteriocin was expected to be within 10-20 kDa. The diminishment in the inhibitory effect of fraction SEC F16 was likely due to low concentration. (D) Total ion chromatograms of each fraction showed the major peak of gnavocin at 9.6 minutes and a minor peak at 7.5 minutes, labeled with a red asterisk. SAX FT: Strong anion exchange flow-through, SAX W1 and W2: loaded SAX columns washed with 20 mM Tris, pH 7.5, and SEC: Size exclusion chromatography.

To better understand the nature of the antibacterial molecule, we boiled the cell-free supernatant and saw a loss of inhibitory effect. This indicated that the antibacterial molecule could be a heat-sensitive bacteriocin or a labile small molecule. Further confirming that the antibacterial molecule is a protein, we saw that incubating with proteinase K removed the inhibitory effect of RJX1127 CFS against RJX1120 (Fig.1B). Additionally, we used three molecular weight cut-off (MWCO) ultra-centrifugal filters 3 kDa, 10 kDa, and 30 kDa to estimate the molecular weight of the bacteriocin. Concentrated samples from all three MWCO spin filters retained the inhibitory effect (Fig. 1B). This result suggested that the protein may be either medium to large in size or the presence of multiple active proteins.

### Activity-guided purification revealed that gnavocin was an unmodified 12 kDa bacteriocin

To identify active proteins, we started purifiying from 3-day old culture of RJX1127 cell-free supernatant. After concentrating proteins using a 3 kDa MWCO membrane and buffer exchanging, we performed strong anion exchange (SAX) chromatography to separate proteins. Interestingly, the flow-through and two wash fractions with 0M NaCl inhibited the growth of our selected indicator strain, RJX1120, suggesting the active protein did not bind the SAX column at pH 7.5 (Fig. 1C, D, and Supplemental Fig. 2). Hence, the protein had either a net positive charge or was neutral at this pH. Since the second wash fraction from SAX (W2) showed activity and had the fewest distinct proteins by SDS-PAGE, we decided to continue with W2 fraction to further seperate proteins via size-exclusion chromatography (SEC) (Supplemental fig. 2, 3). We detected a protein with a molecular weight within the range of 10 to 15 kDa on SDS-PAGE gel. This protein started to elute from fraction 11 (SEC F11), but primarily eluted in fraction 16 (SEC F16). The SEC F16 significantly reduced the growth of RJX1120, while it did not completely inhibit growth (Fig. 1C). This could be due to a low concentration of the active protein as we mentioned that the protein eluted in multiple SEC fractions (Supplemental Fig. 2 and 3). Nevertheless, the result indicated that the bacteriocin eluted in fraction SEC 16 was responsible for the inhibitory effect. We named this active protein gnavocin

We ran fractions with bioactivity on an LC-MS/MS system in denaturing conditions, that is, in the presence of acetonitrile and formic acid. Consistent with SDS-PAGE, we observed only one major peak in the chromatogram of our purified protein fraction SEC F16, which eluted at 9.6 minutes. We also observed a minor peak with the same intact mass and identical fragmentation eluted at 7.5 minutes (Fig. 1E, Supplemental Fig. 2, 3, and 4). This is atypical for intact protein and suggests that gnavocin may exist with two distinct folds, despite having identical primary structures, even in the presence of denaturing conditions. Deconvoluting the intact mass spectrum for gnavocin, we observed that the intact mass of the most abundant protein was 12,083.724 Da. From manual analysis of the MS/MS spectrum, we observed 2 stretches of consecutive cleavages along the amino acid backbone corresponding to amino acid motifs VNFDV and LGNGPV. We searched for these sequences in the producer strain RJX1127 genome and found only one hit (accession number WP_054338201). This annotation for this gene was ‘unknown protein’, and it contains a well-predicted signal peptide (by SignalP 6.0^28^), with a cleavage site predicted at alanine 25 (Fig. 2, Supplemental Fig. 5). Once the signal peptide was removed from the complete protein sequence, the predicted accurate mass of the mature bacteriocin was 12,083.723 Da, which was less than 1 ppm of the observed mass of 12,083.717 Da. Moreover, by using ProSight Lite^23^, the match between the observed and theoretical masses of gnavocin without the signal peptide, together with well-fragmented peptides from both N- and C-termini, suggests that mature gnavocin has no post-translational modifications (Fig. 2).

**Figure 2:**
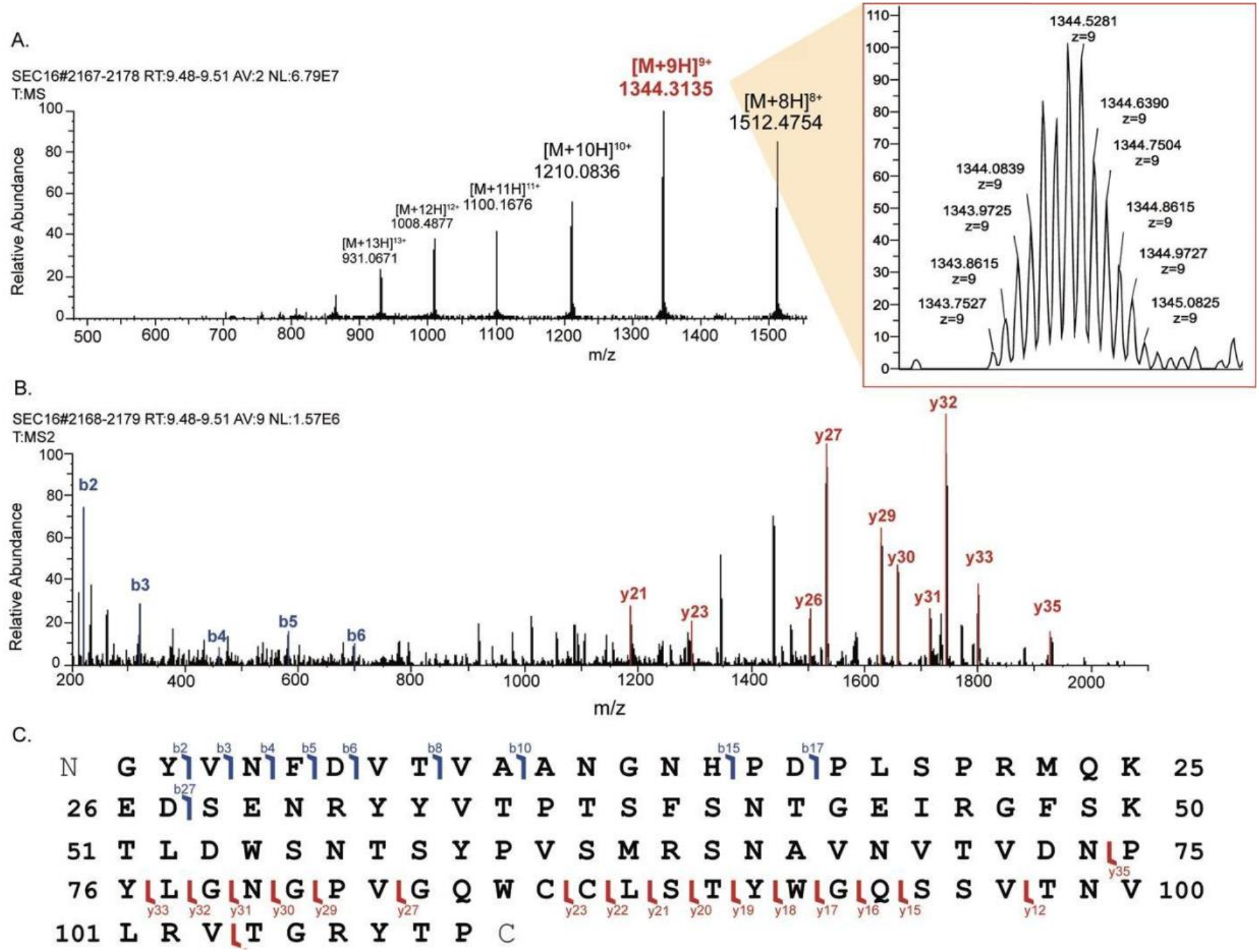
Protein sequence and fragments of gnavocin detected by LC-MS/MS. (A) Multiple charge states of gnavocin at 9.6 minutes in MS1 spectra confirmed the proteinaceous feature of gnavocin (left). Isotopic mass of *m/z* 1344.3135 was well-resolved (right). (B, C) Fragment ions of the precursor ion *m/z* 1344.3135 were observed in MS2 spectra. Matching between observed and theoretical fragmented ion masses of the candidate protein sequence as determined by ProSight Lite.

### The biosynthetic gene cluster of gnavocin was broadly distributed among *M. gnavus,* yet the production level of gnavocin varied

To assess the distribution of the gnavocin gene in other bacterial species, we looked for homologs of the gnavocin gene in the NCBI database. The gnavocin gene was unique in *M. gnavus* with no close homologs in other organisms. On the other hand, using the protein sequence of gnavocin as a query sequence for BLASTp, the result showed that *Roseburia spp. 499* shared a low-identical protein with 35% identity (Supplemental Fig. 6A). Among *M. gnavus* strains, two variants of gnavocin were found: a variant present in most genomes, which we described here, and a less frequent variant with 97% nucleotide identity (12 SNPs), resulting in a single coding substitution of 81N to 81Y (Supplemental Fig. 6C)

We next studied the broader genomic context of the gnavocin gene and found a putative biosynthetic gene cluster (BGC) based on the co-localization of genes and conservation across isolate genomes (Fig. 3A). The putative BGC was highly conserved among *M. gnavus* strains with 92.7% nucleotide identity of the overall BGC (Supplemental Fig. 6A). Within the BGC, we detected genes that are homologs to an ABC-transporter system, L,D-transpeptidase, and a gene containing the glycoside hydrolase GH-25 domain in the opposite orientation (Fig. 3A).

**Figure 3:**
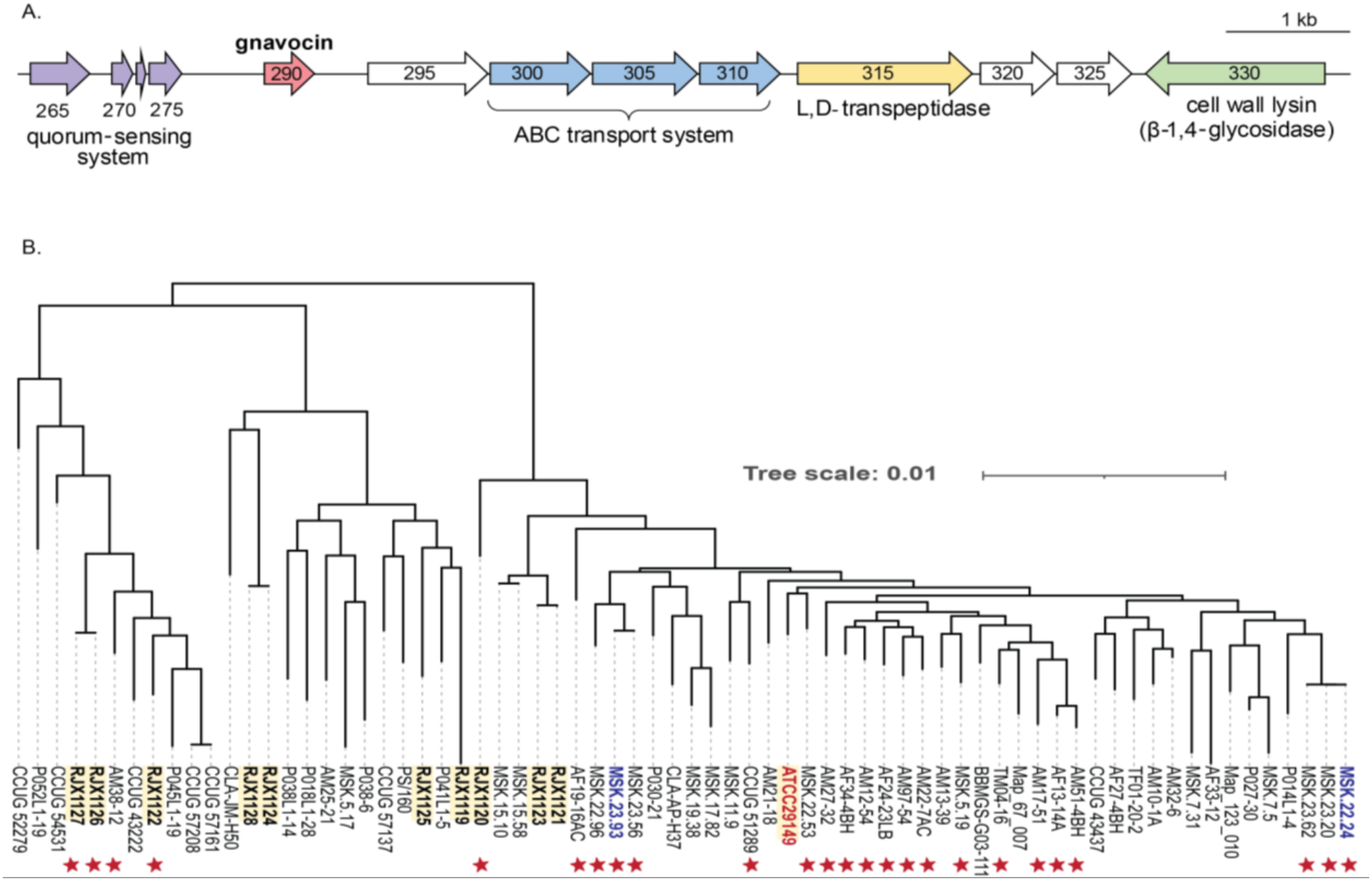
Biosynthetic gene cluster (BGC) of gnavocin and its distribution among *M. gnavus*. (A) The hypothetical BGC was determined with genes that are co-localized with gnavocin genes across genomes. The last three digits of each gene’s accession number in RJX1127 NIHV01000012.1 were shown (CDL21_09XXX). (B) *M. gnavus* strains that possess gnavocin BGC (within 97% pairwise identity) are labeled with red stars, and strains involved in competition screening are bolded in black and highlighted. The type strain ATCC29149 is bolded in red. Two strains MSK.22.24 and MSK.23.93 were obtained later for studying gnavocin level shown in Supplemental Figure 6B. The phylogenetic tree of 70 *M. gnavus* strains was generated by BV-BRC 3.54.6.

Bioinformatic tools, such as antiSMASH 7.0 and BAGEL4, could not recognize the gnavocin gene or find any other similar bacteriocin from the database. This result suggested the novelty of gnavocin itself and its BGC. Interestingly, antiSMASH 7.0 detected a quorum-sensing system that was located closely to the gnavocin gene (Supplemental Fig. 7). On the phylogenetic tree using RAxML, the gnavocin BGC was shown to be distributed in multiple *M. gnavus* strains that were isolated from both healthy people and people with IBD (Fig. 3B). Surprisingly, the indicator strain RJX1120 was found to possess the gnavocin BGC. However, by running targeted LC-MS and analyzing the area under the curve of m/z 1344.4200±5ppm from twelve strains, we observed low to no level of gnavocin detected in the supernatant of RJX1120 compared to other strains, such as RJX1126, RJX1127, and MSK.22.24 (Supplemental Fig. 6B). The level of gnavocin in strain RJX1122 was inconsistent across different biological replications (Supplemental Fig. 6B).

### Gnavocin has a narrow antibacterial spectrum against closely related *M. gnavus*

To determine the minimum inhibitory concentration (MIC) of gnavocin to the indicator strain, RJX1120, a broth dilution assay using a 96-well plate was performed. The indicator strain RJX1120 was completely inhibited at 3 *μ*g/mL of gnavocin, roughly 0.25 µM (Supplemental Fig. 8). Double MIC (2X, or 6 μg/mL) relative to RJX1120 was used to determine the antibacterial spectrum. We tested eleven *M. gnavus* strains and eighteen other bacterial species, including twelve Gram-positive and six Gram-negative species. Under testing conditions, gnavocin completely inhibited *M. gnavus* strains ATCC35913, RJX1120, RJX1121, RJX1122, and RJX1128, and significantly decreased growth strains RJX1123, RJX1125, and ATCC29149. For Gram-positive bacteria, the growth of two *Bifidobacteria* species*, B. adolescentis* ATCC15703 and *B. pseudocatenulatum* YIT11952 were also negatively impacted with gnavocin (Fig. 4A, B). Meanwhile, no Gram-negative bacteria were inhibited by gnavocin. Surprisingly, *Phocaeicola vulgatus* FDAARGOS_1098 was induced by gnavocin. We attempted to expand the list of testing Gram-negative bacteria. Unfortunately, most of them did not grow in neither solely defined media (DM) nor supplemented DM with 10% or even 50% BHI. This suggests a narrow antibacterial spectrum of gnavocin in our testing conditions. On the other hand, we have noticed that another strain possessing gnavocin BGC and producing gnavocin, RJX1122, was susceptible to the tested amount of gnavocin. We suspected that RJX1122 was overwhelmed by the total gnavocin from its self-producing gnavocin and testing gnavocin, which could exceed its immune capacity. Alternatively, when adding gnavocin to a freshly inoculated culture, the gnavocin immunity proteins may not have yet been activated.

**Figure 4:**
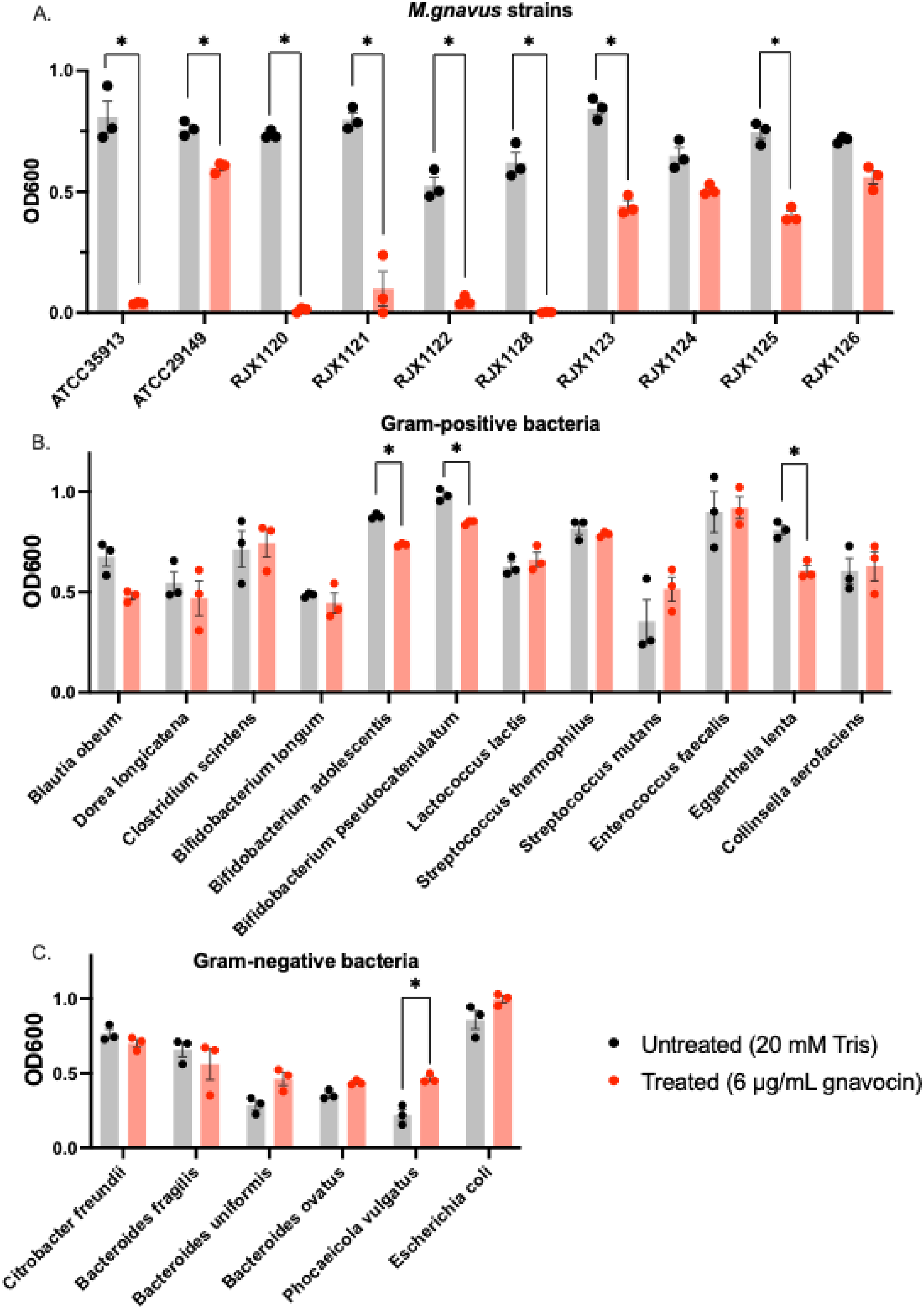
A narrow antibacterial spectrum of gnavocin. Bacterial strains were tested with gnavocin at a concentration 2 times the Minimum Inhibitory Concentration relative to the indicator strain, RJX1120 (6 μg/mL, or roughly 0.5 μM). Strain IDs were recorded in the method section. The experiments were performed in three replicates. Unpaired two-tailed T-test with the Benjamini-Hochberg correction was used for multiple comparison to compare means between the treated and untreated groups, where the desired Q for false discovery rate (FDR) was set at 5%. The error bars represent means with SEM. * represents discoveries with q < Q.

### Loss of inhibitory activity in gnavocin disruption mutants

To verify whether the gnavocin gene is necessary for inhibition, we attempted to disrupt the gnavocin expression in *M. gnavus* RJX1127 using the Clostron mutagenesis technique.^20^ Unfortunately, we could not transform Clostron plasmids into IBD-associated *M. gnavus* strains RJX1122, RJX1126, and RJX1127, potentially due to unique restriction-modification systems in these strains.^16^ However, we obtained another strain, MSK.22.24, that harbored gnavocin BGC and produced high levels of gnavocin (Supplemental Fig. 6B). The MSK.22.24 strain was successfully transformed, and the gnavocin gene was disrupted with an intron insertion between nucleotides 343 and 344 on the sense strand (Fig. 5A). Whole-genome sequencing also confirmed that the intron insertion within the gnavocin gene was the only change. Consistent with our expectation, gnavocin was no longer detected by LC-MS in the gnavocin-disruption mutant, MSK.22.24 *Δgna* (Fig. 5B). By treating the indicator strain RJX1120 with the cell-free supernatant obtained from either MSK.22.24 wildtype (MSK.22.24 WT) or MSK.22.24 *Δgna* mutant, we observed that RJX1120 was only susceptible to supernatant of the MSK.22.24 WT (Fig. 5C).

**Figure 5:**
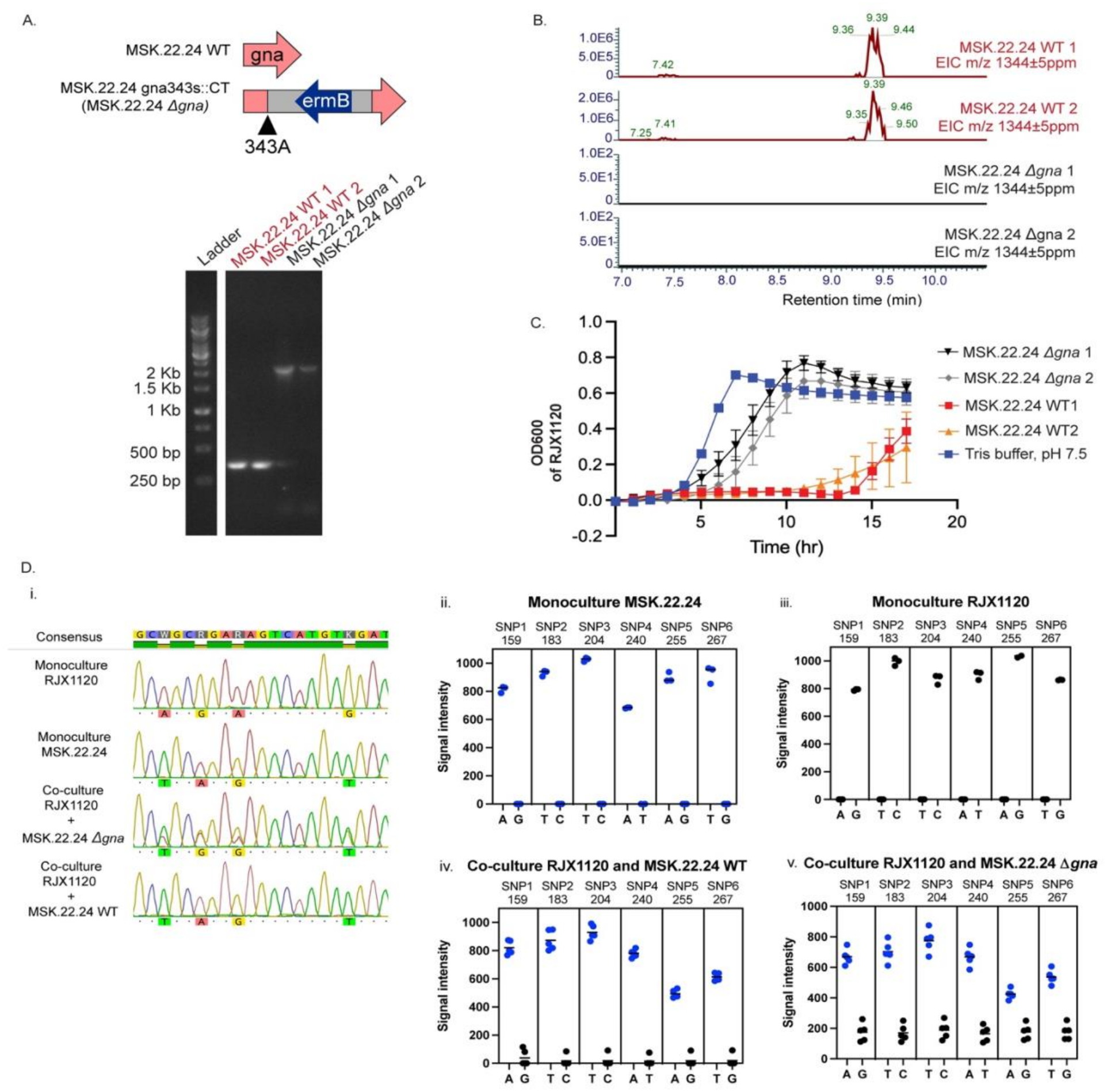
*M. gnavus* MSK.22.24 mutants with disrupted gnavocin gene lost inhibitory activity. (A) A diagram shows the disruption within gnavocin gene after 343^rd^ adenine by an integrated intron with ermB resistance gene, resulting in 2.2 kDa band observed on a DNA gel. (B) The extracted ion chromatogram showed the absence of gnavocin peak (m/z 1344±5ppm) in MSK.22.24 *Δgna* mutants. (C) The indicator strain RJX1120 grew normally after being treated with cell-free supernatant from MSK.22.24 *Δgna* mutants, while it remained susceptible to cell-free supernatant from MSK.22.24 wildtypes. (D) The importance of gnavocin in intraspecies competition was performed in co-culture between RJX1120 with either MSK.22.24 WT or MSK.22.24 *Δgna.* (D.i) DNA sequence alignment of amplified rfbB gene between monocultures and co-cultures showed mulitple single-nucleotides polymorphisms (SNPs), helping distinguish *M. gnavus* RJX1120 from *M. gnavus* MSK.22.24 strains. (D.ii-v) Quantification based on signal intensity at different six SNPs indicated the presence of RJX1120 was higher in co-culture with MSK.22.24 *Δgna* mutants. The experiment was performed with three biological replicates for each monocultures and five biological replicates for each co-cultures. The line represents the mean.

To study the role of gnavocin in *M. gnavus* intraspecies competition, we grew liquid co-culture *in vitro* between the indicator strain RJX1120 and either MSK.22.24 WT or MSK.22.24 *Δgna.* We analyzed amplicons of the rfbB gene, which is involved in glucorhamnan biosynthesis and moderately variable for *M. gnavus*, to distinguish two strains in the co-cultures.^22^ Amplicons with 332 base pairs of the rfbB gene contained about 14 single nucleotide polymorphisms (SNPs). Most SNPs were observed in Sanger sequencing with overlapped peaks. The fluorescent signal intensity of 10 SNPs were recorded to estimate and compare the abundance of each strain in co-cultures. We found that RJX1120 was absent in three (out of five) co-cultures with gnavocin producers MSK.22.24 WT. Interestingly, the inhibition of RJX1120 was not observed in the co-cultures with gnavocin disruption mutants MSK.22.24 *Δgna.* Additionally, by placing the signal intensity of same nucleotides from two co-cultural conditions side by side, we found more significant difference across SNPs present in the RJX1120 than in the MSK.22.24 (Supplemental Fig.10). This observation suggested that although the RJX1120 could grow in the presence of gnavocin, its abundance was significantly lower comparing to growing in the absence of gnavocin. Altogether, these results confirmed that gnavocin is necessary for inhibition and intraspecies competition.

### Gnavocin gene is prevalent in Crohn’s disease patients and expressed in people

The discovery of gnavocin produced by *M. gnavus* in the laboratory setting does not directly indicate whether this bacteriocin itself is relavent to IBD or if it is expressed in people. To resolve these questions, we first interrogated public metagenomics and metaproteomics for correlations with gnavocin. We applied MetaQuery to rapidly detect the presence and abundance of the gnavocin gene in human gut metagenomes.^21^ The gnavocin gene was significantly higher in Spanish patients with Crohn’s disease than healthy controls. Meanwhile, the gnavocin gene was insignificant between Spanish patients with ulcerative colitis and healthy controls (Fig. 6A), consistent with *M. gnavus* being implicated in Crohn’s but not ulcerative colitis. When investigating the PRISM cohort data ^10,29^, both the prevalance and abundance of the gnavocin gene was significantly enriched in Crohn’s disease over healthy controls using a diagnosis-dependent zero-inflated model to account for samples with no gnavocin detected. As seen with the Spanish cohort, gnavocin was not significantly enriched in ulcerative colitis patients (Fig. 6B).

**Figure 6:**
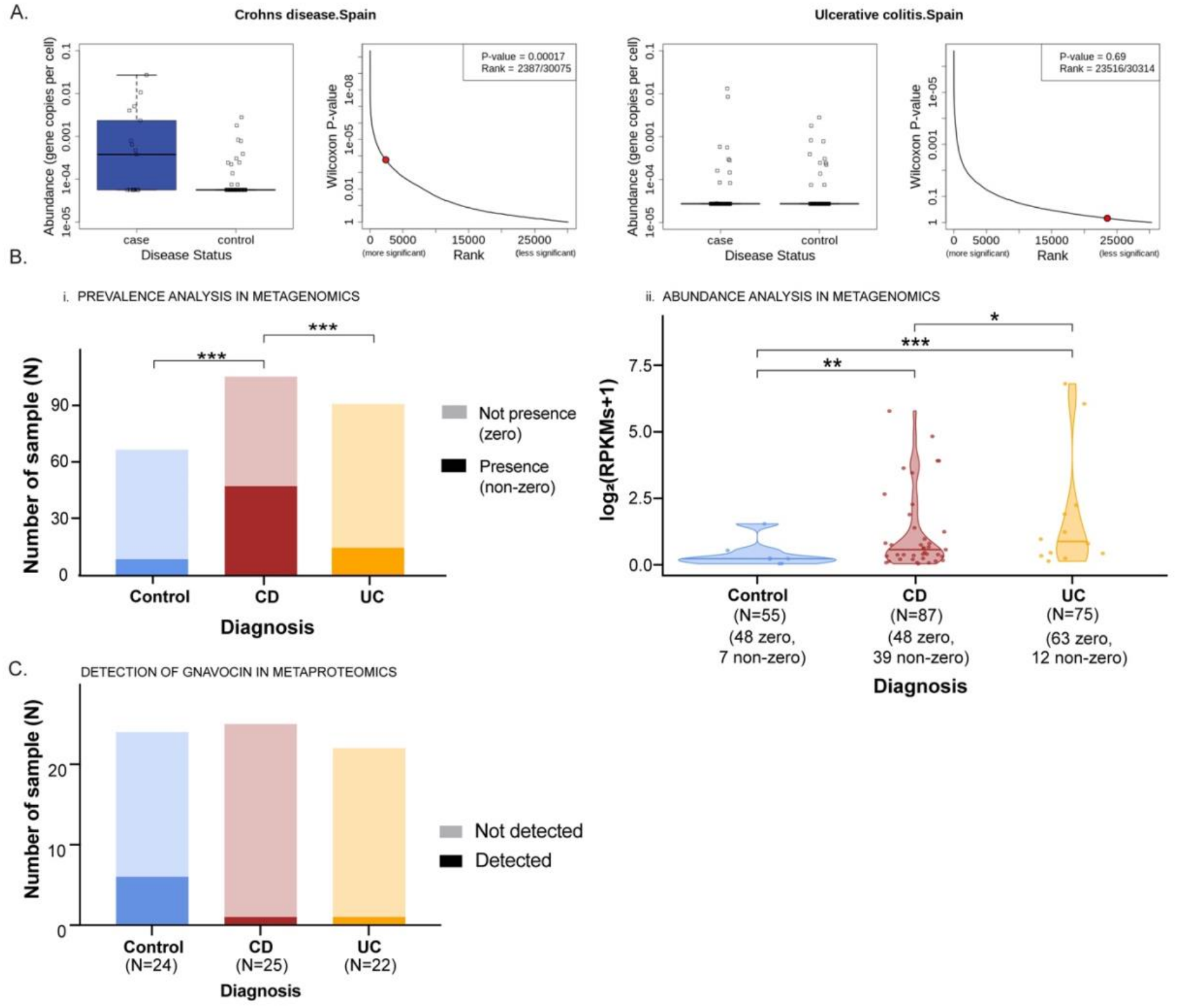
Gnavocin is detected in humans. (A) The gnavocin gene was significantly higher in Spanish Crohn’s Disease patients compared to healthy controls via MetaQuery. (B) Prevalence analysis (i) and abundance analysis (ii) of gnavocin gene from a study by Franzosa et al. P-values for prevalence and abundance analysis were based on estimated marginal means of zero-inflation portion and non-zero portion, respectively. * represents p<0.05, ** represents p<0.01, and *** represent p<0.001. For the abundance analysis, scores for the model were AIC(∼1): 476.6 and AIC(∼Diagnosis): 456.2. (C) Detection of a tryptic peptide of gnavocin in pediatric proteomics dataset generated by Zhang et al. Control: Healthy control, CD: Crohn’s Disease, UC: Ulcerative colitis.

The presence of the gnavocin gene in human metagenomes does not necessarily guarantee gnavocin expression in the human gut. To determine if gnavocin is expressed in the human gut, we mined previously collected metaproteomics data from ascending colon, descending colon, and terminal ileum samples of healthy controls and pediatric IBD patients.^30^ We found a tryptic peptide from gnavocin, TLDWSNTSYPVSMR, in one patient with Crohn’s disease, one patient with ulcerative colitis, and six healthy controls (Fig. 6C, Supplemental Table 4). Another tryptic peptide of gnavocin, YYVTPTSFSNTGEIR, was also detected, but the assigned donor information was absent from the metadata. Since the gnavocin gene is unique to *M. gnavus*, these results suggest that gnavocin is produced by *M. gnavus* in human guts.

## DISCUSSION

Disturbance to the human gut microbiome can inappropriately modulate the immune system, and worsening inflammatory diseases, including Crohn’s disease.^31^ Being one of core members in the human gut, *M. gnavus* is an early-colonizing bacterium and is maintained at low abundance throughout adulthood. However, the abnormal elevation of *M. gnavus* observed in Crohn’s disease has raised concerns about its potentially detrimental impacts on host wellness.^15,16^ Here, we identified and purified a novel antibacterial molecule, gnavocin, that engaged in interbacterial antagonism, providing one possible explanation for the bloom of *M. gnavus* observed in people with Crohn’s disease. Even though the gnavocin BGC is widely distributed among *M. gnavus* strains, the expression of gnavocin was variable under our laboratory conditions. It was intriguing that a few strains are susceptible to gnavocin, although they harbor the gnavocin BGC. This suggests that the gnavocin BGC is regulated or may not be expressed under the same conditions by all strains, despite high conservation of the locus.

Phylogenetically, at least two distinct clades of *M. gnavus* exist, and the species exhibits great genomic diversity among strains.^15,16,18,32^ Indeed, many disease-associated strains possess additional genes that may enable them to adapt to the inflammed gut, such as oxidative stress response, adhesion, antibiotic resistance, and production of antimicrobial molecules.^15,18^ To identify more uncharacterized antimicrobial molecules from *M. gnavus* genomes, we utilized natural product predicting tools, such as BAGEL4 and antiSMASH 7.0. In our study, these tools were unable to detect or annotate the BGC of gnavocin in *M. gnavus* genomes. Hence, studying functional microbial metabolites from *M. gnavus* overall still relies on experimental work. Nevertherless, the limitation in detecting gnavocin not only reveals its unique sequence, but also suggests the diversity of bacteroicins that has not yet fully explored. Hence, the discovery of gnavocin could contribute to expanding the predictive scope of those existing tools to other natural product classes.

To date, only a handful of bacteriocins have been reported from a related *M. gnavus* E1: Ruminococcin A (RumA), Ruminococcin C (RumC)^33,34^, and we recently described a broad-spectrum bacteriocin from *M. gnavus* RJX1121, mediterrocin.^35^ However, genes for RumA, RumC, and mediterrocin are absent in the *M. gnavus* RJX1127 genome, suggesting that the inhibitory effect we observed in *M. gnavus* RJX1127 was not due to those bacteriocins. To confirm the necessity of gnavocin for the observed activity, we successfully interrupted the gnavocin gene in *M. gnavus* MSK.22.24. Lacking functional gnavocin abolished the ability of MSK.22.24 to inhibit the indicator strain (Fig. 5D). We have also attempted to generate gnavocin-knockout strains in IBD-associated strains but have not yet been successful. This challenge in knocking out genes in RJX1126, RJX1127, and RJX1122 could be due to differences in genomes among *M. gnavus* strains. The presence of different restriction methylation (R-M) systems and multiple DNA methylation motifs among *M. gnavus* strains could restrict their ability to uptake foreign DNA.^16^ It is also worth mentioning that most reported bacteroicin BGCs, including gnavocin, are not part of the *M. gnavus* core genome. They are likely uptaken from the environment through horizontal gene transfer.

The putative biosynthetic gene cluster was determined by comparison of genes that co-localize with the gnavocin gene across *M. gnavus* genomes (Fig. 3A). By searching and aligning DNA, we found that the gnavocin gene and its putative biosynthetic gene cluster appear to be exclusive to *M. gnavus*. The result from the Basic Local Alignment Search Tool (BLAST) using the protein sequence showed that *Roseburia spp. 499* shared a poorly conserved homologous protein to gnavocin (35% amino acid identity). Additionally, alignment of gnavocin BGC with the hit from *Roseburia spp. 499* showed substantial differences, such as two copies of a gnavocin-like protein and the absence of genes encoding L,D-transpeptidase, glycoside hydrolase, and accessory gene regulator B in *Roseburia spp. 499*. Therefore, we concluded that *Roseburia spp. 499* did not have the gnavocin BGC (Supplemental fig. 6A).

On the other hand, the presence of a putative L,D-transpeptidase and accessory gene regulator B (agrB) in the gene cluster was also exciting to us. A typical penicillin-binding-protein has D,D-transpeptidase activity that catalyzes 4-3 crosslinks of peptide stems, a crucial step in peptidoglycan synthesis.^36,37^ Because D,D-transpeptidase is the target of penicillin and other β-lactam antibiotics, resistant bacteria evolved to have L,D-transpeptidase, which catalyzes 3-3 cross-links instead.^36^ The majority of *M. gnavus* strains have two copies of L,D-transpeptidase gene in their genomes; however, *M. gnavus* strains harboring gnavocin BGC have a third copy. This third L,D-transpeptidase could play an important role relating to gnavocin activity, potentially as an immunity protein. Similarly, only *M. gnavus* strains with the gnavocin BGC were found to possess a homolog to agrB gene, which is a part of the quorum-sensing system named accessory gene regulator (agr) found in some Gram-positive bacteria^38^. In Staphylococci, the agr system regulates multiple virulence factors, including the secretion of toxin hemolysin and biofilm formation.^39^ Since the agr system is located within the gnavocin BGC, we speculated that gnavocin might be regulated by this system. Determining the regulation of gnavocin and its mechanism of action are ongoing investigations in the lab. Investigating gnavocin and its quorum-sensing system will significantly contribute to our understanding of dynamics at play between health- and disease-associated *M. gnavus*.

To show relevance of gnavocin in IBD, we searched across public databases. Results from MetaQuery and bioinformatic analysis revealed that the prevalence of gnavocin gene is significantly differentt in patients with Crohn’s disease than healthy controls from many cohorts. The abundance of gnavocin gene is also significantly higher in patients with Crohn’s disease, as shown in the Spanish cohort and the study by Fransoza et al (Fig. 6). Gnavocin trypsin-digested peptides were also detected in intestinal mucosal-luminal interface samples from both healthy control and IBD pediatric patients (Fig.6C). In the vast number of publicly available metaproteomics, the frequency with which we detected gnavocin fragments was considerably low. The apparent low expression of gnavocin may be due to a variety of factors. Zhang et al. showed that the proportion of human proteins to microbial proteins is significantly higher in Crohn’s disease and ulcerative colitis patients, potentially due to upregulation of pro-inflammatory proteins.^30^ In addition, gnavocin is only produced by certain strains of *M. gnavus,* and not all Crohn’s patients have blooms of *M. gnavus*. Metaproteomics analytical methods also require that intact proteins be present in a sample from which tryptic fragments are generated before analysis. Hence, gnavocin may artificially be suppressed in a complex system like the metaproteome. In this case, a targeted mass spectrometry or antibody-based detection method will be more reliable to quantify the level of gnavocin in IBD patients. Nevertheless, gnavocin was indeed produced by *M. gnavus* and detected *in vivo*.

Unlike ruminococcin A, ruminococcin B, and mediterrocin, which have broad antibacterial spectrum against both related *M. gnavus* strains and a few pathogens, gnavocin has a narrow spectrum of activity against only other *M. gnavus*, including health-associated strain ATCC35913 (Fig. 4). Models by Palmer et al. have demonstrated that bacteria favor narrow-spectrum antibiotics/bacteriocins at low density to effectively target key competitors while conserving their energy.^40^ According to a review by Heilbronner et al. on bacteriocins, gnavocin could serve as an example of spatial segregation, where it is effective against nearby bacteria that colonize within the same niche.^12^ In our study, the impact of gnavocin on the broader gut microbiome or its relevance in disease models has not yet been investigated. Despite a narrow-spectrum activity, gnavocin may lead to gut dysbiosis if sensitive *M. gnavus* strains are keystone species in the healthy gut, or if IBD-associated *M. gnavus* strains replace immune-tolerant health-associated ones.

Overall, our study revealed gnavocin, a unique bacteroicin produced by *M. gnavus*, that may give select strains a competitive benefit within their community. Future work will determine whether certain disease-associated strains of *M. gnavus* could trigger pro-imflammatory responses, and whether gnavocin mediates displacement of healthy strains in the gut. As the inflammation in Crohn’s disease closely ties to gut micrbiome disturbance, studying gut microbe-derived antimicrobial molecules, such gnavocin, will give us insights about microbial competition dynamics and, perhaps, specific targets for reducing inappropriate inflammatory activation trigged by microbes.

## MATERIALS AND METHODS

### *M. gnavus* strains and growth conditions

ATCC35913 and ATCC29149 were isolated from healthy human fecal samples. RJX1119 was isolated from the fecal sample of the infant treated with multiple antibiotics. Strains RJX1120 to RJX1127 were isolated from biopsies of IBD patients, and RJX1128 was isolated from stool of IBD patients.^16^ All strains of *M. gnavus* were anaerobically grown at 37°C in a defined medium (DM) as described in Henke et al., 2019^22^; the detailed recipe can be found in the supplemental document. Starter cultures were grown for 16 hours overnight in a Coy vinyl anaerobic chamber filled with 5% H_2_, 85% N_2_, and 10% CO_2_. Working liquid cultures were inoculated with a 1:1000 ratio of starter culture in fresh DM and grown for 3 days.

### Initial inter-strain competition screening

We screened for inhibition via two methods, one with sterile spent media containing secreted soluble antibiotic factors, and one with soft agar over bacterial colonies pre-grown on agar plates. Twelve plates were made corresponding to twelve strains of *M. gnavus:* RJX1119, RJX1120, RJX1121, RJX1122, RJX1123, RJX1124, RJX1125, RJX1126, RJX1127, RJX1128, ATCC29149, and ATCC35913 (Supplementary Table 1).

In the sterile spent media method, each *M. gnavus* strain was inoculated into 5 mL of a chemically defined medium (DM, recipe in Supplemental Table 3) and grown for three days anaerobically. The spent media was collected by centrifuging and filtering with a 0.2 μm H-PTFE membrane. A soft agar containing the indicator strain was prepared and poured onto plates, when solidified, 10 μL of filtered spent media from twelve *M. gnavus* strains was spotted on top of the agar. Twelve plates (one for each indicator strain) were incubated at 37°C overnight and then checked for zones of inhibition.

In the colony overlay method, twelve spots of each strain were grown on the DM plates by spotting 10 μL from each starter culture tube. This process was repeated to make twelve identical plates. The bacterial colonies were grown overnight in the incubator. A soft agar DM was prepared with 50% agar and transferred into the chamber while still warm. The soft agar was aliquoted and inoculated with a 1:1000 ratio of each starter culture. After gently reversing a few times to mix, the newly inoculated soft agar medium was poured over the bacterial colonies, allowing for cell-to-cell contact between the strains being screened. Plates were also incubated at 37°C overnight. Zones of inhibition were measured the following morning.

### General bacteriocin bioactivity assays

The indicator strain *M. gnavus* RJX1120 was inoculated from a 1:1000 ratio of starter cultures grown the day before. To provide quantitative and more consistent results, the bioactivity assay was performed in liquid form using microtiter plates. In flat-bottom 96-well plates, 90 μL of freshly inoculated RJX1120 culture was treated with 10 μL of concentrated cell-free supernatant generated from producer strain *M. gnavus* RJX1127. The OD600 values were measured overnight using a kinetic microplate reader Cerillo Rayo S600 inside the anaerobic chamber.

### Purification of gnavocin from *M. gnavus* RJX1127

Gnavocin was purified from spent cultures by following bioactivity and repeated fractionation. A 300 mL culture of RJX1127 was harvested after 72 hours. The supernatant and cells were separated by centrifugation at 4°C, maximum speed (4200 rpm); the cells were then removed using 0.2 μm PES vacuum filters. Cell-free supernatant (CFS) was further concentrated to 20 mL using Masterflex® L/S tangential flow filtration with a 3 kDa Minimate™ capsule in a cold room. Concentrated CFS was desalted with PD-10 Sephadex G-25 resin columns into 20 mM Tris, pH 7.5. Then, 20 mL of desalted concentrate was run through a 5 mL HiTrap Q FF anion exchange column. Fractions containing bioactivity were obtained by washing the column twice with 5 column volume of 20 mM Tris, pH 7.5 each time. Other proteins retained in the column were removed with 5 column voume of 20 mM Tris mixed with 1 M NaCl. The flow-through was reloaded onto the anion exchange column 2 to 3 times, followed by the same process as needed. Fractions with bioactivity were concentrated by an Amicon Ultra 3 kDa MWCO centrifugal filter. The bioactive protein was purified using a Cytiva Superdex 75 Increase column on an ÄKTA go FPLC system with 20 mM Tris, pH 7.5, at a flow rate of 0.8 mL/min. Gnavocin eluted after 19 minutes in fractions 15-17. Gnavocin was detected via SDS-PAGE gel and stained with Coomassie blue. Its activity was tested on the indicator strain RJX1120.

### LC-MS/MS acquisition and analysis

Fractions or samples containing gnavocin (10 μL) were injected into an LC-MS/MS system (Thermo Fisher Scientific Vanquish UHPLC and Orbitrap Exploris 120). Proteins were separated over a 250 mm monolith ProSwift™ RP-4H LC Column (Thermo Fisher Scientific) over 22 minutes with a flow rate of 0.150 μL/min. The mobile phase contained water (with 0.1% formic acid) and acetonitrile (with 0.1% formic acid), with the acetonitrile concentration gradient increasing from 5% to 100%. Chromatographic and mass spectroscopic data were acquired using Xcalibur software (Thermo Fisher Scientific). A gnavocin-targeted method was used to obtain better-quality MS/MS data; the inclusive mass list for MS/MS were the +9H charge state (*m/z* 1344.4289 ± 5 ppm) and the +8H charge state (*m/z* 1521.3540 ± 5 ppm). Data were viewed and analyzed using the FreeStyle software (Thermo Fisher Scientific).

To re-confirm the protein sequence of gnavocin and its fragmentation from the LC-MS, the deconvolution data of gnavocin MS2 spectra was imported into ProSight Lite^23^ along with the candidate protein sequence. The mass difference threshold was set at 10 ppm. Annotated MS2 spectra was then done by Adobe Illustrator.

### Spectrum of antibacterial activity

Starter cultures of representative strains were grown from glycerol stock overnight. They were inoculated with a 1:1000 ratio in fresh DM or DM supplemented with 5% BHI. First, they were treated with 2X MIC of gnavocin (relative to the indicator strain RJX1120) generated from *M. gnavus* RJX1127. The optical density at a 600 nm wavelength (OD600) after 17 hours was compared with that of untreated cultures. Three replicates were performed for each strain.

Gram-positive bacteria tested in the spectrum of activity assay were *Ruminococcus obeum/Blautia obeum* ATCC 29174, *Dorea longicatena* JCM11232, *Clostrodium scindens* ATCC35704, *Bifidobacterium longum* ATCC15697, *Bifidobacterium adolescentis* ATCC15703*, Bifidobacterium pseudocatenulatum* YIT11952*, Roseburia intestinalis* L1-82*, Lactococcus lactis* DIAB120, *Streptococcus thermophilus* ATCC19258*, Streptococcus mutans* ATCC 25175, *Enterococcus faecalis* DIAB157*, Eggerthella lenta* DIAB165/RJX1626, and *Collinsella aerofaciens* ATCC25986/JCM10188. Gram-negative bacteria were *Citrobacter freundii* ATCC8090*, Bacteroides fragilis* ATCC 25285/NCTC 9343*, Bacteroides uniformis* ATCC 8492*, Bacteroides ovatus* ATCC 8483*, Phocaeicola vulgatus* FDAARGOS_1098, and *Escherichia coli* GCM39-10-2-9-3-1. Their identity was confirmed by sequencing the 16S V1-V3 amplification primers (Supplemental Table 2). They were also grown anaerobically in DM, DM supplemented with 10% Brain Heart Infusion (BHI) media, or DM with 50% BHI.

### Gnavocin BGC identification and distribution

Homologs of the gnavocin gene were identified among publicly available *M. gnavus* genomes from NCBI database by BLAST search. This work was done in Geneious Prime software. The result from Geneious provided us names of strains and contigs where the homolog was found. By submitting GenBank files of those contigs to CAGECAT clinker^24^, a bioinformatic tool used to align and visualize gene clusters, we identified other genes that co-located with the gnavocin gene. The hypothetical gnavocin BGC was searched again among *M. gnavus* strains and other outgroups, such as *Ruminococcus flavefaciens*, *Akkermansia muciniphila*, *Faecalibacterium prausnitzii,* and *Escherichia coli*. The distribution of gnavocin BGC was demonstrated along the phylogenetic tree of *M. gnavus*, which was constructed with BV-BRC’s bacterial genome phylogeny tool version 3.54.6^25^ and visualized with iTOL^26^. AntiSMASH 7.0 was also used to putatively assign the BGC corresponding to gnavocin in the *M. gnavus* RJX1127 genome (NIHV01000012.1)^27^. From antiSMASH, we were also able to putatively identify an agr quorum-sensing system located upstream of the gnavocin gene.

### Gnavocin knock-out mutants

An *M. gnavus* mutant lacking an intact gnavocin gene was generated by following the Clostron mutagenesis methodology, in which the gene of interest was disrupted by inserting an intron.^20^ Briefly, the intron target site and the intron-targeting region were identified by the Perutka method. The plasmids pMH-gnavocin containing the intron targeting region were generated by ligation at HindIII and BsrGI restriction sites using the NEB Quick Ligation kit. Plasmids pMH-gnavocin and pRK24 (which is responsible for the conjugative system) were transformed into *E. coli* HB101 via heat shock. *E. coli* transformants were selected for resistance to chloramphenicol (25 μg/mL) and tetracycline (10 μg/mL). *E. coli* HB101 with two plasmids (pMH-gnavocin and pRK24) was grown overnight in liquid LB under the selective pressure of chloramphenicol and tetracycline. The next day, 1 mL of HB101 culture was centrifuged for a minute (1.00 rpm) and washed twice with 1X PBS solution to remove residual antibiotic. The cell pellet of HB101 was resuspended with 200 μL of overnight *M. gnavus* cultures (RJX1127, MSK.22.24, or RJX1122) grown in 5 mL of BHI media inside the anaerobic chamber. The mixture was spotted on non-selective Brain Heart Infusion (BHI) agar plates and incubated at 37°C overnight. *M. gnavus* colonies that took up pMH-gnavocin were selected on BHI plates with thiamphenicol (15 μg/mL) and *E. coli* were counter-selected with cycloserine (250 μg/mL) over 72 hours. The identity of successfully transformed *M. gnavus* was confirmed by 16S Sanger sequencing. Successful disruption mutants were screened on selective BHI plate containing erythromycin (10 μg/mL) and confirmed by detecting intron insertion via PCR. A more extended DNA sequence (2.2 kb) was expected on agarose gel. The supernatant from the mutants was collected after three days of growth for analysis of the absence of gnavocin.

### Liquid co-culture and analysis

Three starter cultures were inoculated and grown overnight for the indicator strain RJX1120, the gnavocin producer MSK.22.24 WT, and the gnavocin mutant MSK.22.24 *Δgna*. The next day, after normalizing the optical density to approximately 1.0 for all three strains, 5 µL of each normalized culture was added to 5 mL of fresh DM to prepare monocultures. On the other hand, 5 μL of the indicator strain RJX1120 was added with 5 µL of either the MSK.22.24 WT or 5 µL of the MSK.22.24 *Δgna* mutant to 5 mL of fresh DM for co-cultures. Liquid monocultures and co-cultures were grown for two days at 37°C, gently shaken at 150 RPM. After two days, the supernatant was separated from the cells. The filtered supernatant (9 μL) was injected into LC-MS for gnavocin detection, while the cell pellets were kept for genomic DNA extraction. Genomic DNA (gDNA) extraction was performed following the protocol provided with the Thermo Scientific GeneJET Genomic DNA Purification Kit. The quality and concentration of genomic DNA were measured with Thermo Scientific NanoDrop 2000

To distinguish between two *M. gnavus* strains, RJX1120 and MSK.22.24, from the co-cultures, a 322 base pair stretch of the rfbB gene (NZ_JAAIRN010000055.1, locus tag: G4985_RS17785) was amplified, and Sanger sequencing was performed by Azenta GENEWIZ. The abundance of each *M. gnavus* strain in co-cultures will be estimated from fluorescence signal intensities across single-nucleotide polymorphisms using SnapGene Viewer 7.1.1.

### Bioinformatic models for the prevalence and abundance of gnavocin

Using output files from ShortBRED, gene expression levels in raw RPKM were used as the response variable for constructing two generalized mixed effect models:

1. In one model, a constant zero-inflation term (∼1) was used, to represent the case where prevalence of the gnavocin gene has equivalent probability across groups. Model: glmm(RPKM ∼ diagnosis, ziformula = ∼1, family = ziGamma(link = "log")).
2. In the other, a diagnosis-dependent zero-inflation term (∼diagnosis) was used, to allow the probability of prevalence to differ across groups. Model: glmm(RPKM ∼ diagnosis, ziformula = ∼diagnosis, family = ziGamma(link = "log"))

These models both use Gamma zero-inflation with a log link function. These models were then compared using the Akaike Information Criterion (AIC) to assess whether allowing prevalence rates to vary by diagnosis group results in a stronger model performance.

To study if the diagnosis affects whether the gnavocin gene detected, the model including the diagnosis-dependent zero-inflation term was used to show the difference in prevalence attributable to disease grouping, regardless of the outcome of the AIC comparison. A post-hoc set of pairwise estimated marginal means comparisons was performed on the zero-inflation term from this model. These results show the significant difference in prevalence relative to the control group.

To study if the diagnosis affects how much gnavocin gene that were detected, the model with the lower AIC (better performance) was selected for another set of post-hoc estimated marginal means pairwise comparisons on the main predictor term, which is present in both models.

These estimated marginal means considered the conditional (non-zero) observations to show the difference in abundance attributable to disease grouping. These results show the significant differences in abundance (excluding zero observations) between all present groups.

## DATA AVAILABILITY

LC-MS data was available in MassIVE MSV000103140. Genome of the gnavocin disruption mutant, MSK.22.24 *Δgna*, can be found in supplemental attached file.

## ACKNOWLEDGEMENT

We would like to thank the Center for the Study of Inflammatory Bowel Disease at Massachusetts General Hospital (Pilot subaward from P30DK043351) and the University of Illinois Chicago for startup funding that supported this work. We would like to thank Aditi Kanaan for help screening, Philip Wasson, Caleb Andersen, Michael Federle, Jack Arnold, and Mark Mimee for assistance and troubleshooting for recombinant expression of gnavocin in various hosts.

## AUTHOR CONTIRBUTIONS

M.T.H. conceptualized the study, acquired funding for the experiments. M.T.H. and N.T.T.P. conceived and designed the study. Y.S. constructed the plasmid pMH-gnavocin and transformed into *E. coli* HB101. A.S.W. performed metagomics searching from public IBD datasets. S.E.B performed prevalence and abundance analysis The method for bioinformatics was written by S.E.B.. A.K. performed co-culture expriment. N.T.T.P. acquired data and performed LC-MS, and analysed data. N.T.T.P wrote the orignial draft. M.T.H. reviewed, commented, and edited.

